# Sex-Specific Involvement of the Matrix Remodeling Enzyme LOXL2 in HFpEF

**DOI:** 10.64898/2026.12.14.774056

**Authors:** Maria Bauer, Marta Martinez Yus, Diego Almodiel, Travis Brady, Mahin Gadkari, Philip Azarcon, Fumin Chang, Puvada Sreevarsha, Kavitha Nandakumar, Lakshmi Santhanam, Jochen Steppan

## Abstract

**Background:** Heart failure with preserved ejection fraction (HFpEF) is a highly morbid disease without a curative treatment that is overrepresented in post-menopausal women. Collagen deposition surrounding cardiomyocytes is a hallmark of HFpEF, driving cardiac fibrosis and dysfunction. However, limited understanding of the underlying pathomechanisms and effect of sex has impeded the development of targeted therapies addressing these structural alterations. In this study we investigated whether inhibition of matrix crosslinking can lead to improvement of the HFpEF phenotype in males and females.

**Methods and Results:** We used a 2-hit rat model (obese ZSF1 rats plus Sugen5416) that recapitulates principal characteristics of human HFpEF. We found a significant, male-specific upregulation of lysyl oxidase like 2 (LOXL2), a member of the primordial LOX family of enzymes that are central to matrix establishment, maintenance, and fibrosis in the left ventricle of animals with HFpEF. Obese male ZSF1 rats exhibited a robust HFpEF phenotype with significant diastolic dysfunction in healthy vs HFpEF animals. Ovariectomized obese females demonstrated a more pronounced HFpEF phenotype than ovary intact females – though less severe than HFpEF males. PAT1251, a small molecule inhibitor of LOXL2 reversed the HFpEF phenotype in males but exhibited minimal effect in females. While LOXL2 inhibition did not alter body weight, heart rate, or blood pressure, it reversed increased aortic stiffness that is corresponding with high left ventricular afterload, a key component of ventricular-arterial coupling that also contributes to HFpEF. These latter changes were primarily a function of improved passive stiffness, as evidenced by unchanged vasoreactivity and tensile properties of the aortas.

**Conclusion:** This study demonstrates the distinct involvement of matrix remodeling in males vs. females in the obese ZSF1 rat model of HFpEF. It also illustrates the benefit of selectively targeting LOXL2 in HFpEF in male animals. Therefore, our results provide evidence that sex and menopause specific studies are further warranted to uncover female-sex specific mechanisms that may drive HFpEF.

## Introduction

Heart failure with preserved ejection fraction (HFpEF) has a high mortality rate and affects about 5 million patients in the US.^1^ It is the predominant form of heart failure and its incidence continues to rise.^1–3^ Importantly, HFpEF is a distinct entity that is different from heart failure with reduced ejection fraction (HFrEF). Although recent evidence-based therapies improved clinical HFpEF outcomes, HFpEF management remains largely non-specific, mainly due to the challenge of defining a distinct therapeutic target without provoking systemic side effects.^4^ The lack of well-characterized mechanisms has hindered the development of targeted therapy, with a significant number of treatments of this highly prevalent disease focusing on symptoms – but not consistently addressing the underlying structural changes such as collagen deposition surrounding cardiomyocytes leading to cardiac fibrosis and subsequent dysfunction.^5^

Various large-scale epidemiological studies have demonstrated distinct sex differences in the clinical manifestation of HFpEF.^6^ Importantly, female sex is independently associated with symptomatic HFpEF, diminished quality of life and adverse outcomes, especially in the elderly.^7,8^ Postmenopausal women show greater susceptibility to HFpEF, and manifest sex-related differences in the transcriptomic, morphological, functional and extracardiac domains.^9,10^ They tend to exhibit more pronounced concentric remodeling of the left ventricle, along with a smaller left ventricular size and lower stroke volume, which is offset by a higher resting heart rate to maintain a comparable cardiac output.^11,12^ Additionally, women more frequently develop a thickened, stiff, non-dilated left ventricle.^13^ Measures of both systolic and diastolic dysfunction, as well as stress-adjusted endocardial shortening, tend to be more impaired in women, and become more pronounced with aging.^12^ Moreover, age-related increases in vascular stiffness, enhanced wave reflection, and impaired ventricular-arterial coupling are more marked in women, leading to a greater contribution to left ventricular afterload in heart failure.^14^ Among women with HFpEF and exertional shortness of breath, diastolic reserve is more limited due to higher filling pressures and reduced systemic and pulmonary compliance during exercise.^15^ Together with a diminished adaptive chronotropic response and contractile reserve, these factors significantly contribute to lower peak oxygen uptake and reduced exercise tolerance.^10^

Mechanistically, HFpEF is a structural disease involving cardiac remodeling. Myocardial TGF-β1 activation induces extracellular matrix deposition. This collagen deposition surrounding cardiomyocytes leads to cardiac fibrosis and subsequent dysfunction.^16,17^ Unfortunately, TGF-β1 inhibition is not a perfect therapeutic option due to the toxicity associated with systemic inhibition, such as keratoacanthoma formation, bleeding diatheses, and cardiac toxicity.^18^ An important downstream consequence of TGF-β1 signaling is the activation of matrix remodeling programs. In this regard, lysyl oxidase (LOX) family, that are essential for establishment and maintenance of a healthy extracellular matrix.^16,17^ LOX and LOX-like-2 (LOXL2), are both regulated by TGF-β1 and both are shown to be upregulated in cardiac fibrosis in HFrEF.^19,20^ However, the putative involvement of these enzymes in cardiac remodeling in HFpEF remain unknown. Further, the effect of sex on cardiac remodeling in HFpEF is also unknown. Therefore, in this study, our goals were to examine if matrix remodeling is induced equally in both sexes and determine if the LOX family plays a role in HFpEF.

## Methods

### Animals used

Male and female ZSF1 rats (baseline weight 125-150g) were purchased from Charles River (Wilmington, MA). All animals were maintained in the Johns Hopkins University School of Medicine animal care facility according to Animal Care and Use Committee recommendations. The animals were fed and watered ad libitum and maintained on a 12-hour light/dark cycle.

### HFpEF model

We used obese ZSF1 rats to replicate all major facets of human HFpEF.^21–23^ Male animals were divided into 3 groups: (1) Healthy controls (ZSF1 lean rats), (2) HFpEF (ZSF1 obese rats + Sugen) or (3) HFpEF + intervention (ZSF1 obese rats + Sugen + PAT-1251). Female animals were divided into 4 groups: (1) Healthy controls (ZSF1 lean rats), (2) HFpEF (ZSF1 obese intact rats + Sugen), (3) Ovariectomized HFpEF (ZSF1 obese ovariectomized rats + Sugen), and (4) HFpEF + intervention (ZSF1 obese ovariectomized rats + Sugen + PAT-1251). Male animals in groups (2) and (3) and females in groups (2), (3) and (4) were injected with the VEGF inhibitor SU5416 (100 mg/kg subcutaneous) at 8 weeks of age, and male animals in group (3) and female animals in group (4) were also given the LOXL2 inhibitor PAT-1251 (30 mg/kg/day by oral gavage daily) starting at week 16 (**Figure 1**). Untreated HFpEF animals did not receive treatment to minimize mortality arising from oral gavage in this already vulnerable group. Endpoint measures were conducted in week 22, at which point HFpEF has been fully established.^22^

**Figure 1:**
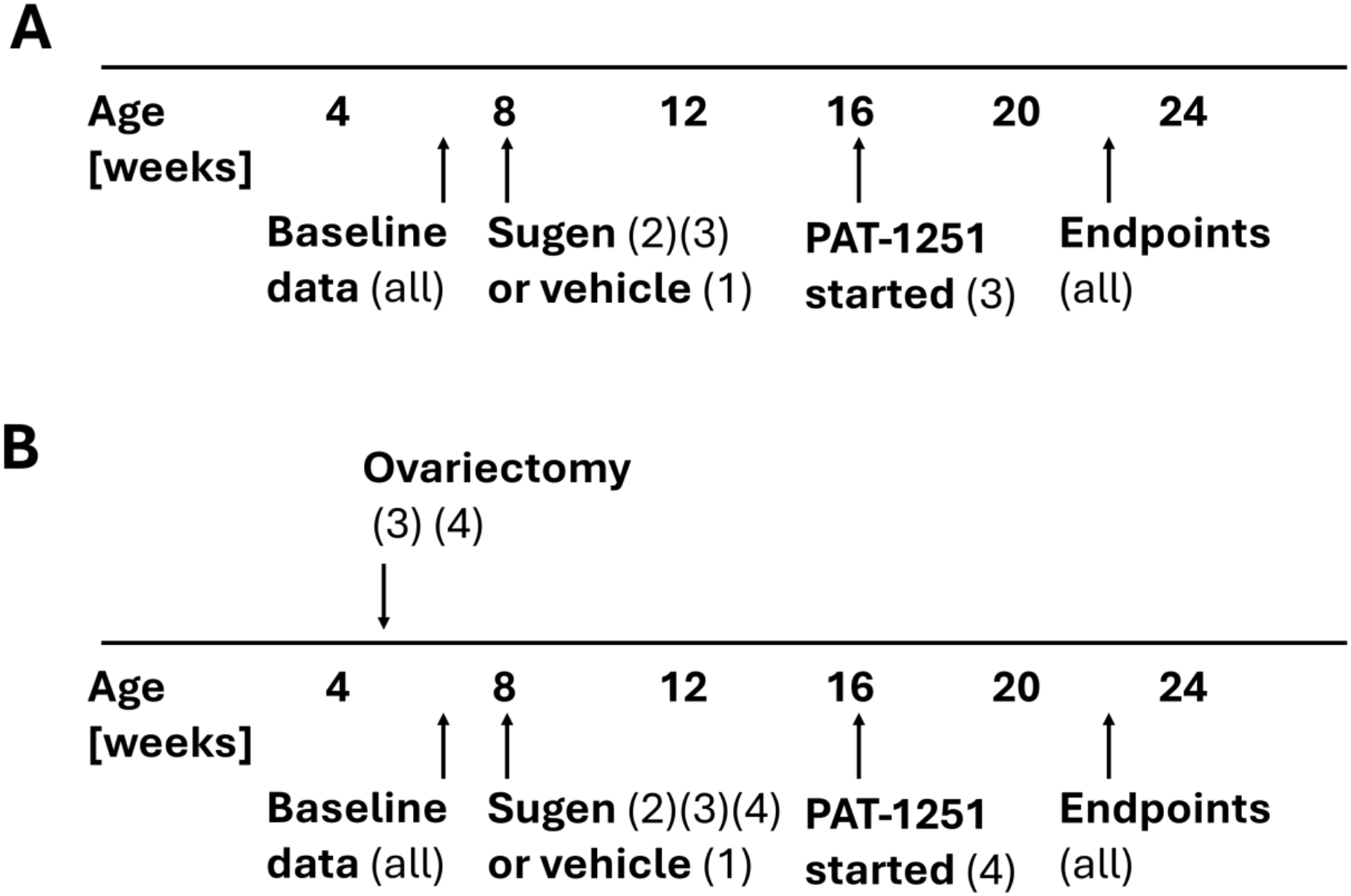
(A) Timeline for male animals. **(B)** Timeline for female animals. Numbers in brackets indicate the corresponding experimental group number for the respective sex. Baseline data and acclimatization to measurements were conducted during week 6 and 7 of life. Obese ZSF1 rats were injected with Sugen (HFpEF group) or vehicle (PAT-1251 treated group) in week 8. Treatment with PAT-1251 by daily oral gave started in week 16 and endpoint measures were conducted in week 22.

### Echocardiography

Briefly, we performed transthoracic echocardiography in conscious rats using the 2100 Visualsonic ultrasound (Toronto, Ontario, Canada) and the Sequoia Acuson C256 (Malvern) system, equipped with a 40 MHz and 15 MHz linear transducer, respectively.^24^ For each rat, three to five values for each measurement were obtained and averaged for evaluation.

### Non-invasive blood pressure measurement

Blood pressure was measured in conscious animals using a tail cuff plethysmography (Kent Scientific).^25–27^ Animals were acclimatized daily to the procedure, with short periods of restraining of awake animals using a plastic cone over 2 weeks. After this, animals were restrained in the translucent plastic cone with the tail being exposed for approximately 15 minutes per measurement. At least 5 measurements were made per animal and averaged.

### Western Blotting

The left ventricle was dissected out and homogenized in mammalian protein extraction reagent (M-PER) supplemented with protease inhibitor cocktail (Roche) and centrifuged at 10,000 × *g*. Proteins in the soluble fraction were quantified using BioRad Protein assay reagent. The MPER insoluble fraction was resuspended in 1.5x Laemmli buffer (adjusted volume based on 100 μl for 1 mg/ml concentration in the soluble fraction) and heated to 95 C for 15 min. Equal amounts of protein were fractionated by SDS-PAGE (Mini-PROTEAN TGX Precast 4–15% gradient gels, Bio-Rad), and electro-transferred onto nitrocellulose membrane (Trans-Blot Turbo Transfer System; Bio-Rad). Membranes were stained with Ponceau S and imaged. Membranes were rinsed and blocked using 3% nonfat dry milk in Tris-buffered saline with 0.1% Tween 20 (TBST). Blots were then incubated with primary antibody in 3% milk and followed by TBST washes. Blots were then incubated with HRP-conjugated secondary antibody in 3% milk followed by TBST washes. Blots were developed with the Clarity Western ECL system (Bio-Rad) and imaged with ChemiDoc Imaging System. In the soluble fraction, GAPDH was used as a loading control. Densitometry analysis was performed using the BioRad Image Lab software. The following antibodies were used: LOXL2 and LOXL3 rabbit monoclonal (Abcam, ab179810 and ab319042; 1:1000), LOX rabbit polyclonal (Invitrogen, PA1-46020; 1:1000), GAPDH mouse monoclonal (Novus Bio, NB300221; 1:5000), goat anti-mouse IgG (H + L)-HRP conjugate (Biorad 1706516; 1:2500), AffiniPure goat anti-rabbit IgG (H + L)-HRP conjugate (Jackson ImmunoResearch, 111035144; 1:2500).

### Quantitative real-time PCR

RNA was extracted from cells and tissue using the Aurum Total RNA Mini kit (Bio-Rad) and reverse transcribed using the iScript cDNA Synthesis kit (Bio-Rad). The expression of LOX and LOXL2 genes was analyzed by real-time PCR analysis using the following primer pairs: LOX-right: 5′-TCA TAG TCT CTG ACA TCC GCC CT-3′, LOX-left: 5′-ACT TCC AGT ACG GTC TCC CGG AC-3′, LOXL1-right: 5’-ACG AAG CGA CCT GTG TAG TG-3’, LOXL1-left: 5’-CAT CCT CAA GGT GCA CGT GAA C-3’, LOXL2-right: 5′-CCA CAC CAA CAT CTT CAG TGT GC-3′, LOXL2-left: 5′-GGC TAT GTG GAG GCC AAG TCC T-3′, LOXL3-right: 5’-GCA CAT TCA GTC ACA CTT CC-3’, LOXL3-left: 5’-CCG GTT GGA CCC ACA GT-3’, LOXL4-right: 5’-ACC ATT GAG TGT GAG CAG GT-3’, LOXL4-left: 5’-CTG GAC GAC ACA GCT GGA TT-3’. 18S was used as a control (housekeeping gene), using the following primer pairs: 18S-right: 5′-GGC CTC CC ACT AAA CCA TCC AA-3′ and 18S-left: 5′-GCA ATT ATT CCC CAT GAA CG-3′.

### RNAscope

RNAscope fluorescence in situ hybridization was performed on formalin-fixed, paraffin-embedded (FFPE) heart sections using the RNAscope Multiplex Fluorescent Reagent Kit (ACD Bio, Bio-Techne) according to the manufacturer’s instructions. Briefly, tissue sections were deparaffinized, subjected to hydrogen peroxide treatment, and underwent heat-induced target retrieval and protease digestion prior to probe hybridization. Sections were incubated with an RNAscope probe targeting LOXL2 mRNA, followed by signal amplification according to the manufacturer’s protocol. LOXL2 transcripts were detected using TSA Vivid 570 fluorophore amplification. Sections were counterstained with DAPI to identify cell nuclei and mounted for fluorescence imaging. Images were acquired using a Leica SP8 confocal microscope equipped with a 63× oil-immersion objective. LOXL2 fluorescence signal and DAPI-positive nuclei were quantified using FIJI (ImageJ). LOXL2 expression was quantified as the total LOXL2-positive fluorescence signal normalized to the number of DAPI-positive nuclei per image.

### Wire myography

Vasoreactivity of isolated aortic rings were studied as previously described.^28–30^ Rings were stretched to a baseline tension of 3,000 mg-force, in 500 mg-force increments following which maximal contractility of the rings to 60 mM KCl was determined. After washing, the aortas were pre-constricted with phenylephrine (10^-6^ mol/L; Sigma-Aldrich) and endothelium-dependent and -independent vasorelaxation responses were determined with acetylcholine (10^-9^ to 10^-5^ mol/L) and sodium nitroprusside (10^-9^ to 10^-5^ mol/L) respectively (Sigma-Aldrich).

### Uniaxial Tensile testing

The elastic properties of intact and decellularized aortic rings were evaluated by tensile testing using an Electromechanical Puller (DMT).^26,27,31^ Briefly, cross-sectional and longitudinal images of thoracic aortic rings were measured, including lumen diameter (*Di*), wall thickness (*t*), and length (*L*), and mounted onto the electromechanical puller. The pins were gradually separated via an electromotor while displacement and force were continuously recorded. Engineering stress (*S*) was calculated by dividing the applied force (*F*) into the initial unstressed cross-sectional area (*S* = *F*/2*t* × *L*; where *t* = thickness and *L* = length of the sample). Engineering strain (*λ*) was defined as the ratio of displacement to the initial stress-free diameter. The stress–strain relationship was modeled by the equation *S* = α exp (*βλ*), where *α* and *β* are constants. These parameters were determined by nonlinear regression and used to generate continuous stress–strain curves. Incremental elastic modulus (*E*_inc_) was determined as the slope of the stress–strain curve at a strain of 0.5 (elastin mediated deformation) and 1.8 (collagen mediated deformation).

### Pulse Wave Velocity (PWV)

Pulse wave velocity was assessed noninvasively at baseline (6 weeks of age), and again at 14 weeks and 22 weeks, using a high-frequency, high-resolution spectral Doppler analyzer.^25,27,32^ Briefly, rats were anesthetized with 1.5% isoflurane and placed supine on a temperature-controlled (37°C) electrode platform. A 20 MHz probe was used to obtain aortic pulse wave recordings at thoracic and abdominal levels, separately at a measured distance of 4 to 6 cm. Simultaneous electrocardiography allowed determination of pulse transit time between the two sites, using the R wave as a temporal reference point. PWV was calculated as the measured distance (in cm) divided by the corresponding pulse transit time (in s) between the two points.

### Statistical Analysis

Data are presented as mean ± standard deviation (SD). Sample size (n) is indicated for each reported value. The people performing the statistical analyses were blinded to the groups. Shapiro-Wilk normality test and Kolmogorov-Smirnov normality test were used to test for and verify Gaussian distribution of data. Two means were compared using Student’s t-test and more than two means were compared by 1-way ANOVA. For multiple (grouped) comparisons, 2-way ANOVA with Bonferroni post-hoc analysis was used. Means were considered to be statistically different at *P* < 0.05.

## Results

### Obese male ZSF1 rats develop a HFpEF phenotype, while females are partially protected

Obese male ZSF1 rats treated with Sugen developed a clear HFpEF phenotype, as demonstrated by elevated indices of ventricular stiffening and diastolic dysfunction (**Figure 2**), and evidenced by preserved LV ejection fraction (EF) and heart rate (**Figure 2**). Cardiac output showed a modest reduction in the obese HFpEF group (**Figure 2**). Interestingly, we did not observe robust left ventricular remodeling, as evidenced by unchanged left ventricular posterior wall thickness in diastole (**Figure 2**). Though there was a trend towards left ventricular internal diameters in systole and diastole, potentially indicating left ventricular dilation (**Figure 2**). In agreement with prior publications, the E/A ratio across the mitral valve did not differ in these rats throughout the experiment (data not shown).^33^ Contrary to the males, obese female rats did not develop a robust HFpEF phenotype, neither in the intact, nor in the ovariectomized cohort (**Figure 3**). Although these females demonstrated a preserved ejection fraction of more than 60% (**Figure 3**), an unchanged cardiac output (**Figure 3**), and only a slight decrease in heart rate (**Figure 3**), there was an inconsistent response in markers of diastolic dysfunction. IVRT increased significantly with obesity, but it did not worsen with ovariectomy (**Figure 3)**. There was no change in the MV E/E’ ratio, neither with obesity, nor with ovariectomy (**Figure 3**). Similarly, global longitudinal strain did not increase in obese female rats, but it rose significantly with ovariectomy (**Figure 3**). Lastly, there was no change in posterior left ventricular wall thickness (**Figure 3**). However, obese females did develop left ventricular dilation (**Figure 3**), a pattern not representative of HFpEF.

**Figure 2:**
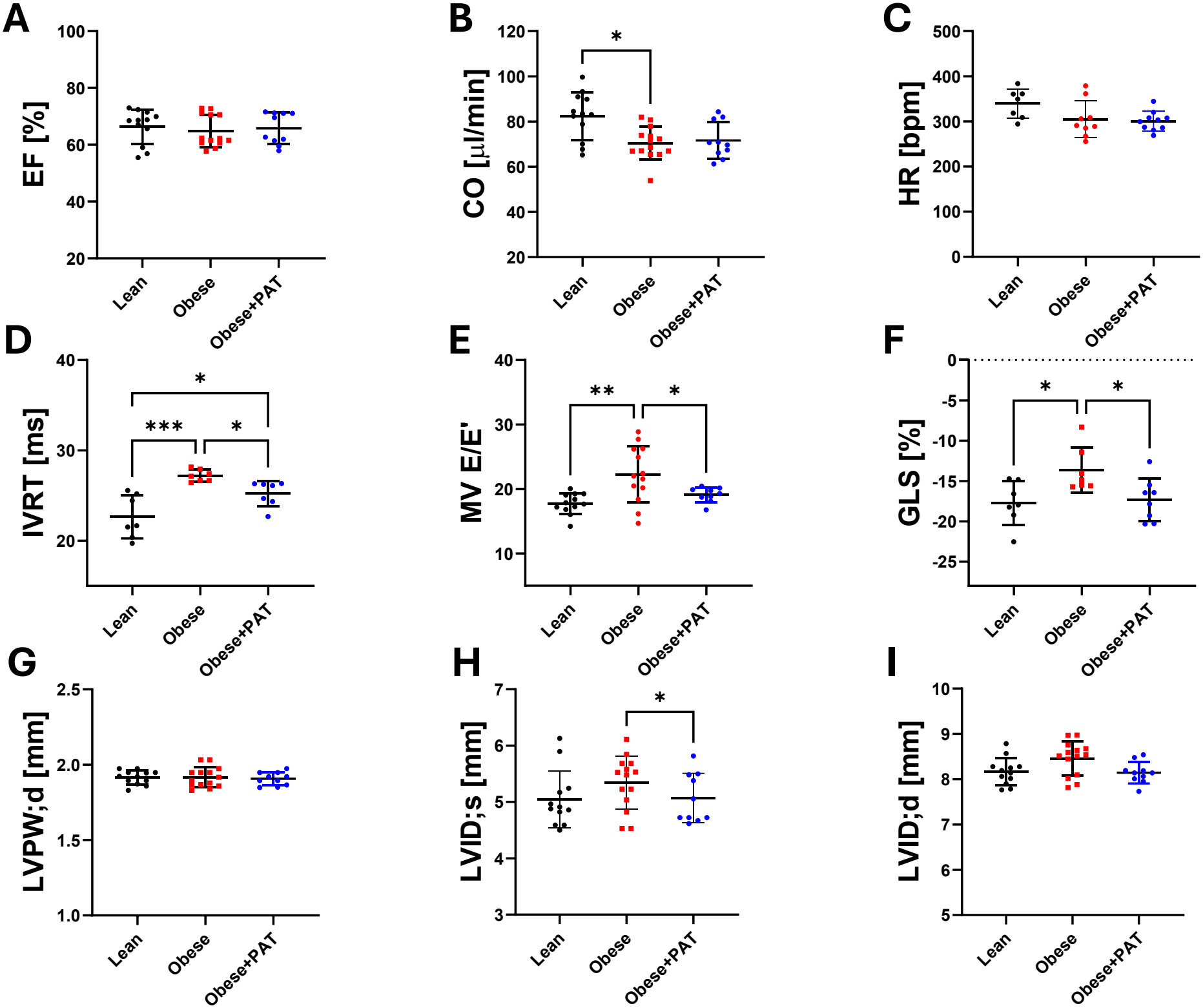
Robust HFpEF phenotype and reversal with PAT-1251 in male rats. **(A)** Ejection fraction is preserved (>50%) in all three groups (lean 66.4±6.00%, n=12; obese: 64.9±5.71%, n=13). **(B)** The is a slight decrease in cardiac output (CO) in obese animals with and without PAT1251 treatment (lean: 82.4±10.5µl/min, n=12; obese: 70.4±7.25µl/min, n=14, p=0.02). **(C)** Heart rate (HR) during the echocardiographic measurements is unchanged in all three groups (: 339±33bpm, n=7; obese: 304±40.8bpm, n=9). **(D)** The isovolumetric relaxation time (IVRT) is significantly increased in obese animals, which can be reversed with PAT1251 treatment (lean 22.6±2.39ms, n=7; obese: 27.2±0.66ms, n=7; p=0.0003; obese+PAT: 25.2±1.40ms, n=7, p=0.04). **(E)** The mitral valve E/E’ ratio (MV E/E’) is significantly increased in obese animals, which can be reversed with PAT1251 treatment (lean 17.8±1.62, n=12; obese: 22.3±4.4, n=13; p=0.002; obese+PAT: 19.1±1.15, n=9, p=0.04). **(F)** Global longitudinal strain (GLS) is significantly increased in obese animals, which can be reversed with PAT1251 treatment (lean:-17.7±2.73, n=7; obese:-13.6±2.78, n=7; p=0.049; obese+PAT:-17.3±2.65, n=8, p=0.04). **(G)** Left ventricular posterior wall thickness in diastole (LVPW;d) is unchanged in all three groups (lean: 1.92±0.05mm, n=12; obese: 1.92±0.07mm, n=14). Both the **(H)** left ventricular internal diameter in systole (LVID;s: lean: 5.05±0.50mm, n=12; obese: 5.34±0.47mm, n=14) and **(I)** the left ventricular internal diameter in diastole (LVID;d: lean: 8.17±0.30mm, n=12; obese: 8.46±0.37mm, n=14) are slightly increased in obese animals with reversal of this by PAT1251. *p < 0.05; **p < 0.01; ***p < 0.001; ****p < 0.0001; HR: heart rate; IVRT: isovolumic relaxation time; MV: mitral valve; GLS: global longitudinal strain; EF: ejection fraction; CO: cardiac output; LVPWT;d: left ventricular posterior wall thickness in diastole; LVID;s: left ventricular internal diameter in systole; LVID;d: left ventricular internal diameter in diastole

**Figure 3:**
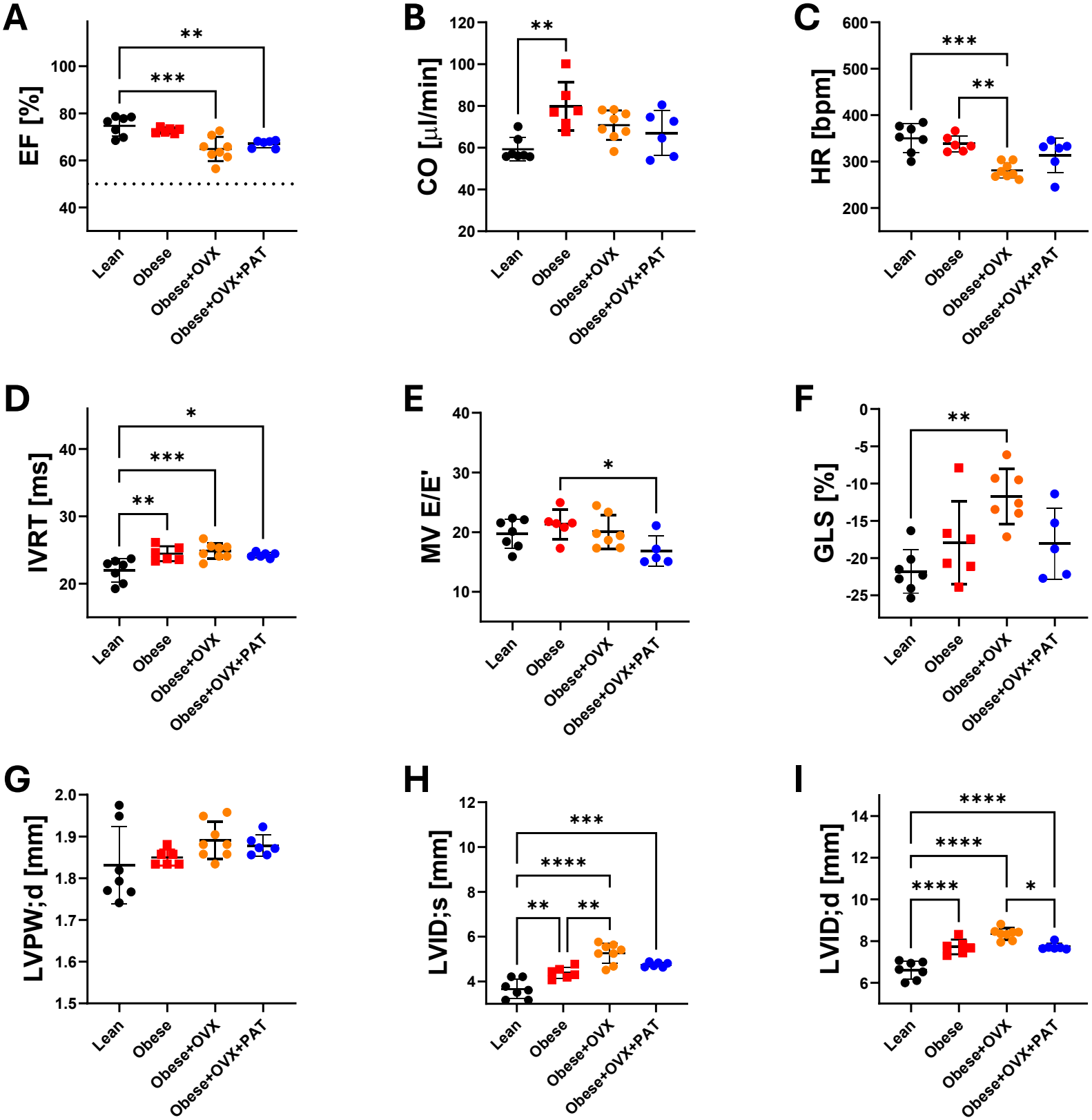
Inconsistent HFpEF phenotype and reversal in female rats (A) Ejection fraction is preserved (>50%) in all three groups (lean females: 74.7±1.64%, n=7; obese females 72.7±1.11%, n=6; obese females + OVX: 64.9±4.26%, n=8; obese females + OVX + PAT: 67.0±1.64%, n=6). **(B)** Contrary to males there is an increase in CO in obese animals, that is not exacerbated with ovariectomy and which does not change with PAT1251 treatment (lean females: 59.3±5.58µl/min, n=7; obese females 79.9±11.55µl/min, n=6; obese females + OVX: 70.8±7.04µl/min, n=8; obese females + OVX + PAT: 67.0±10.71µl/min, n=6). **(C)** Heart rate during the echocardiographic measurements is lower in obese animals (lean females: 350±31bpm, n=7; obese females 338±17bpm, n=6; obese females + OVX: 281±16bpm, n=8; obese females + OVX + PAT: 314±37bpm, n=6). **(D)** The isovolumetric relaxation time is significantly increased in intact obese animals and in obese animals with ovariectomy, which remains unchanged with PAT1251 treatment (lean females: 21.9±1.73ms, n=7; obese females 24.5±1.11ms, n=6, p=0.2; obese females + OVX: 24.8±1.16ms, n=8, p=0007; obese+OVX+PAT: 24.3±0.39ms, n=6, p=0.74). **(E)** The mitral valve E/E’ ratio is only slightly increased in obese animals with and without ovariectomy, and this is ameliorated with PAT1251 treatment (lean females: 19.7±2.46, n=7; obese females 21.3±2.44, n=6; obese females + OVX: 20.1±2.82, n=8; obese+OVX+PAT: 16.8±2.54, n=5, p=0.04 vs obese). **(F)** Global longitudinal strain is significantly increased in obese animals with ovariectomy, which can be partially reversed with PAT1251 treatment (lean females: - 21.8±2.93, n=7; obese females -18.0±5.58, n=6; obese females + OVX:-11.7±3.66, n=7, p=0.003; obese+OVX+PAT:-18.1±4.78, n=5, p= 0.07). **(G)** Left ventricular posterior wall thickness in diastole is unchanged in all three groups (lean females: 1.83±0.09mm, n=7; obese females 1.85±0.02mm, n=6; obese females + OVX: 1.89±0.04mm, n=8). Both the **(H)** left ventricular internal diameter in systole and **(I)** the left ventricular internal diameter in diastole are slightly increased in intact obese animals and even more in obese animals after ovariectomy, the latter of which can be reversed by PAT1251 (LVID;s: lean females: 3.67±0.43mm, n=7; obese females 4.39±0.25mm, n=6, p=0.008; obese females + OVX: 5.56±0.45mm, n=7, p<000.1; LVID;d: lean females: 1.83±0.09mm, n=7; obese females 1.85±0.02mm, n=6, p<0001; obese females + OVX: 1.89±0.04mm, n=7, p<0.0001). *p < 0.05; **p < 0.01; ***p < 0.001; ****p < 0.0001; HR: heart rate; IVRT: isovolumic relaxation time; MV: mitral valve; GLS: global longitudinal strain; EF: ejection fraction; CO: cardiac output; LVPWT;d: left ventricular posterior wall thickness in diastole; LVID;s: left ventricular internal diameter in systole; LVID;d: left ventricular internal diameter in diastole; OVX: ovariectomy.

### LOXL2 protein levels are uniquely regulated in male and female ZSF1 rats with HFpEF

We next compared LOX and LOXL2 protein levels in the extracellular matrix (ECM) of the left ventricle of male rats by Western blotting (**Figure 4A)**. Both enzymes exist in full-length and processed forms, and these were evaluated. Densitometry analysis revealed a distinct trend towards higher full length LOXL2 protein levels in obese males in the ECM (**Figure 4Bi**). Interestingly, this trend was fully absent for processed LOXL2 levels (**Figure 4Bii**). There was a slight trend towards increased Pro-LOX protein levels in HFpEF animals (**Figure 4Ci**), and a strong trend for active-LOX (**Figure 4Cii**).

**Figure 4:**
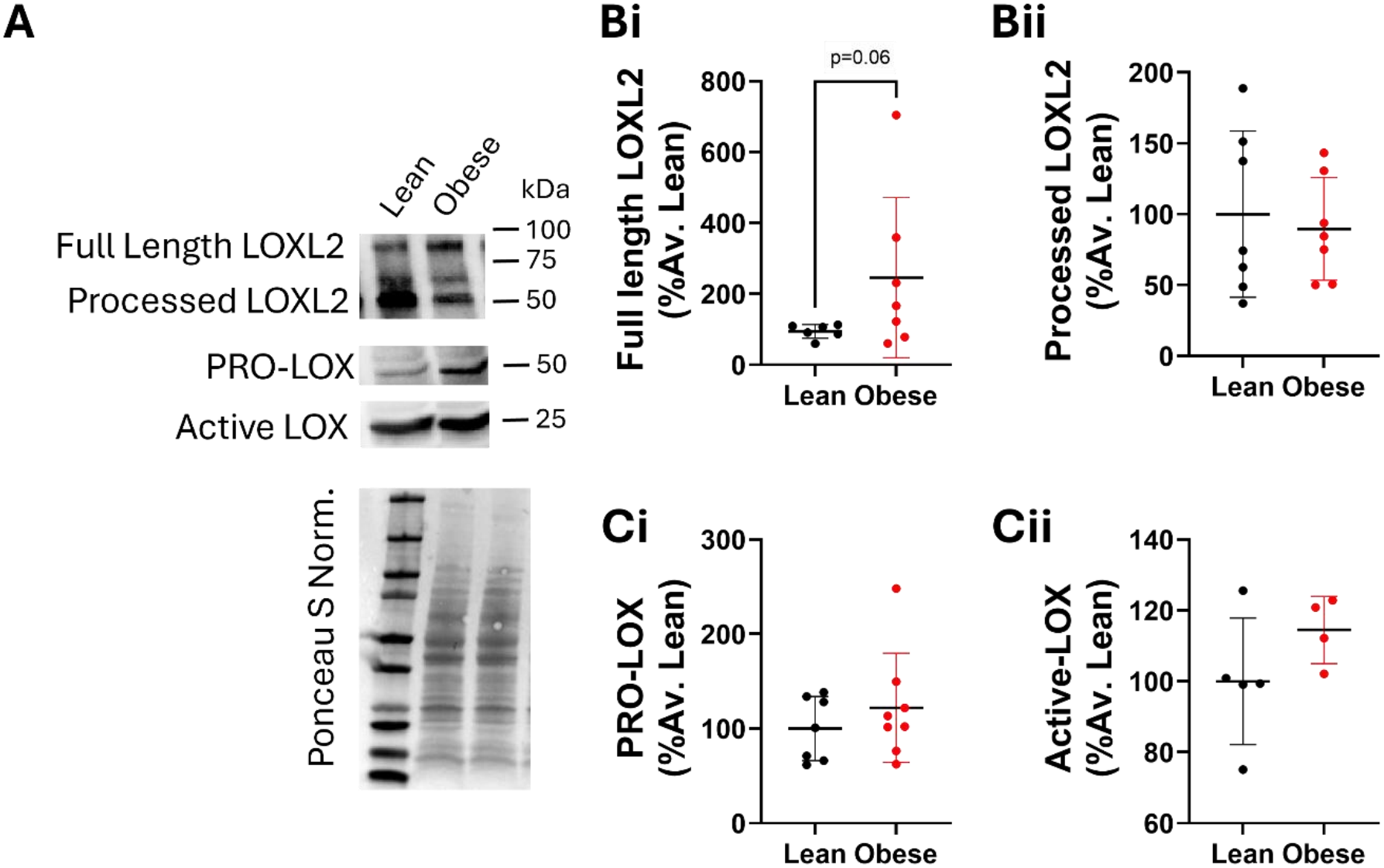
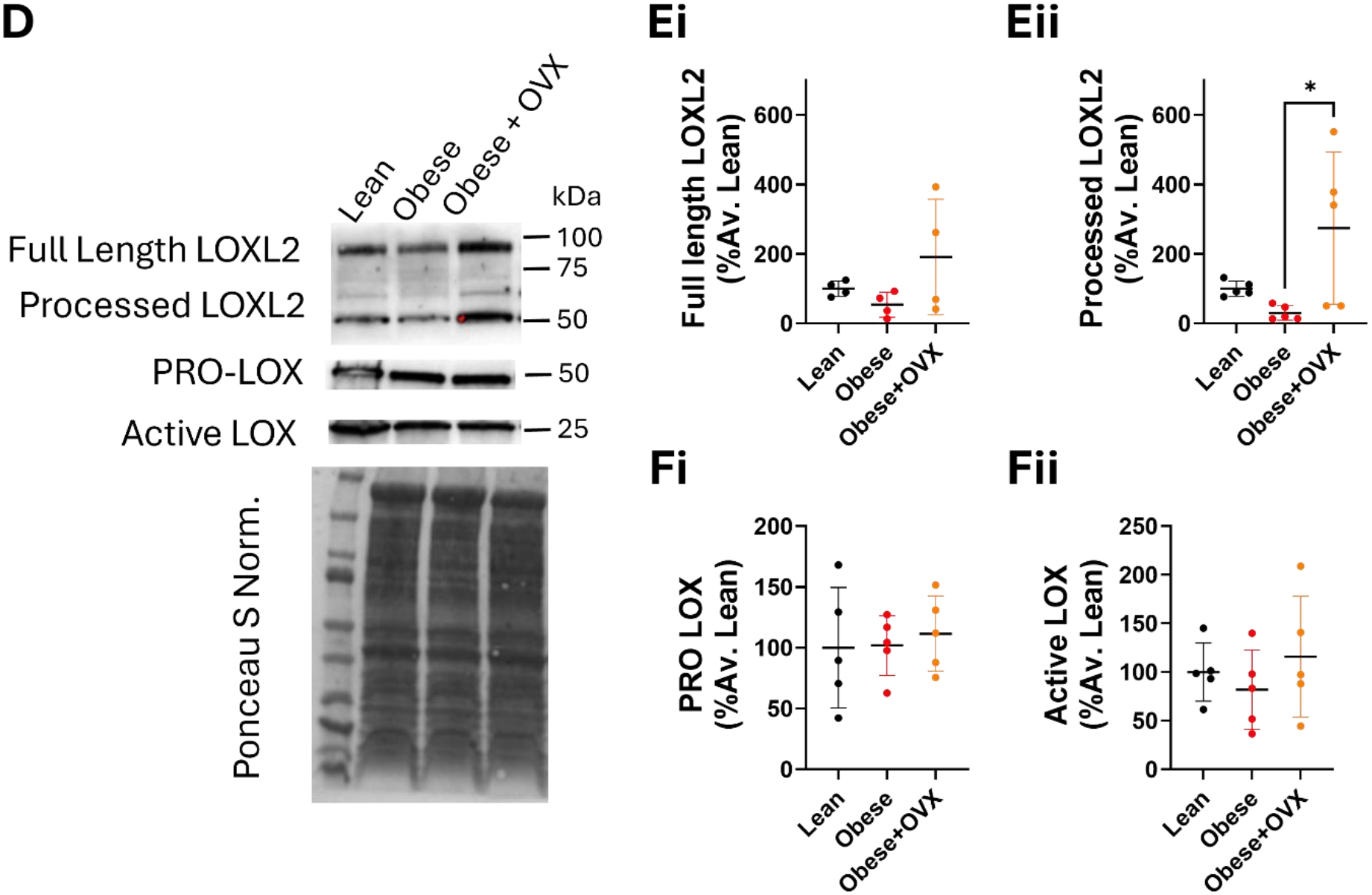
LOXL2 and LOX protein levels in extracellular matrix during HFpEF. **(A)** Representative Western Blots of LOXL2 and LOX in left ventricles from male rats. **(Bi)** Protein levels of full length LOXL2 seem to increase in left ventricles of obese males - though this does not reach statistical significance (lean: n=7, 100.0±23.34; obese: n=7, 246.0±226.4, p=0.06). **(Bii)** There is no change in processed LOXL2 protein levels in obese animals (lean: n=7, 100.0±58.5; obese: n=5, 89.6±36.3). **(Ci)** Protein levels of Pro-LOX do not change significantly in obese animals (lean: n=7, 100.0±33.9; obese: n=8, 121.9±57.6, p=0.19). **(Cii)** Active-LOX protein levels trend upwards in obese animals, though not significantly (lean: n=5, 100.0±17.9; obese: n=4, 114.5±9.47, p=0.08). **(D)** Representative Western Blots of LOXL2 and LOX in left ventricles from female rats. **(Ei)** Protein levels of full length LOXL2 seem to increase in left ventricles of obese females after ovariectomy - through this does not reach statistical significance lean: n=4, 100.0±21.7; obese: n=4, 53.7±35.6; OVX: n=4,191.2±166.3). **(Eii)** There is a change in processed LOXL2 protein levels in obese females, though it does increase significantly after ovariectomy (lean n=5, 100.0±21.6; obese n=5, 30.13.1±20.9; OVX: n=5, 274.3±219.1, p=0.02 for obese vs. obese OVX). **(Fi)** Protein levels of Pro-LOX do not change significantly in either group (lean: n=5 100.0±49.5; obese: n=5, 101.8±24.6; OVX: n=5, 111.6±30.9). **(Fii)** Similarly, active-LOX protein levels do not change in either group (lean: n=5, 100.0±29.4; obese: n=5, 82.0±40.6; OVX: n=5,116.0±62.2). * p <0.05; ** p < 0.01, *** p<0.001

Western Blot of LOXL2 and LOX protein levels in left ventricles from lean, obese, and obese + OVX female rats **(Figure 4D)** showed that in obese females, there was no significant difference in full-length LOXL2 abundance in the extracellular matrix. However, a similar trend (as in the males) could be observed for full-length LOXL2 in obese females that were ovariectomized (**Figure 4Ei**). This was even more pronounced for processed LOXL2 levels, which were significantly more abundant in the extracellular matrix of the obese ovariectomized cohort (**Figure 4Eii**). This pattern was absent for both pro-LOX (**Figure 4Fi**) and active LOX (**Figure 4Fii**).

These findings suggest that females exhibit higher levels of LOXL2 processing than male counterparts.

### LOXL2 inhibition fully reverses HFpEF indices in males but only partially in ovariectomized females

Treating male obese HFpEF animals with PAT-1251 for 6 weeks ameliorated the HFpEF phenotype as evidenced by significantly decreased markers of ventricular stiffening / diastolic dysfunction (**Figure 2**). In the females, treatment with PAT1251 did not change IVRT, but decreased MV E/E’ and showed a trend toward improved global longitudinal strain (**Figure 3**).

### LOXL2 inhibition ameliorates vascular stiffening in the HFpEF phenotype

To define if there is a significant contribution from passive aortic stiffening, we examined basic physiological parameters, PWV, vascular stiffness, and vascular function in our animal model. Obese ZSF1 rats of both sexes gained significantly greater body weight than healthy lean controls (**Figure 5A**). Ovariectomized females were even heavier than ovary intact obese females (**Figure 5A**). Treatment with PAT-1251 did not change weight in either sex confirming that the changes observed with LOXL2 inhibition are not due to weight loss **Figure 5A**). Aortic stiffness, as measured by PWV, was increased in obese animals relative to their lean healthy controls, and in females this was accentuated by ovariectomy (**Figure 5B**). Consistent with our prior findings, LOXL2 inhibition with PAT1251 prevented this vascular stiffening (**Figure 5B**)^31^. Notably, aortic vasoreactivity and tensile properties, assessed by wire myography and electromechanical puller, were not significantly altered in either sex with HFpEF, indicating ruling out passive stiffening of the aorta as a contributing factor to elevated PWV (**Supplemental Figure 1 and 2**). Heart rate also remained relatively unchanged across groups, with the exception of male obese animals (**Figure 5C)**. Similarly, blood pressure remained unchanged across groups (**Figure 5D-F)**.

**Figure 5:**
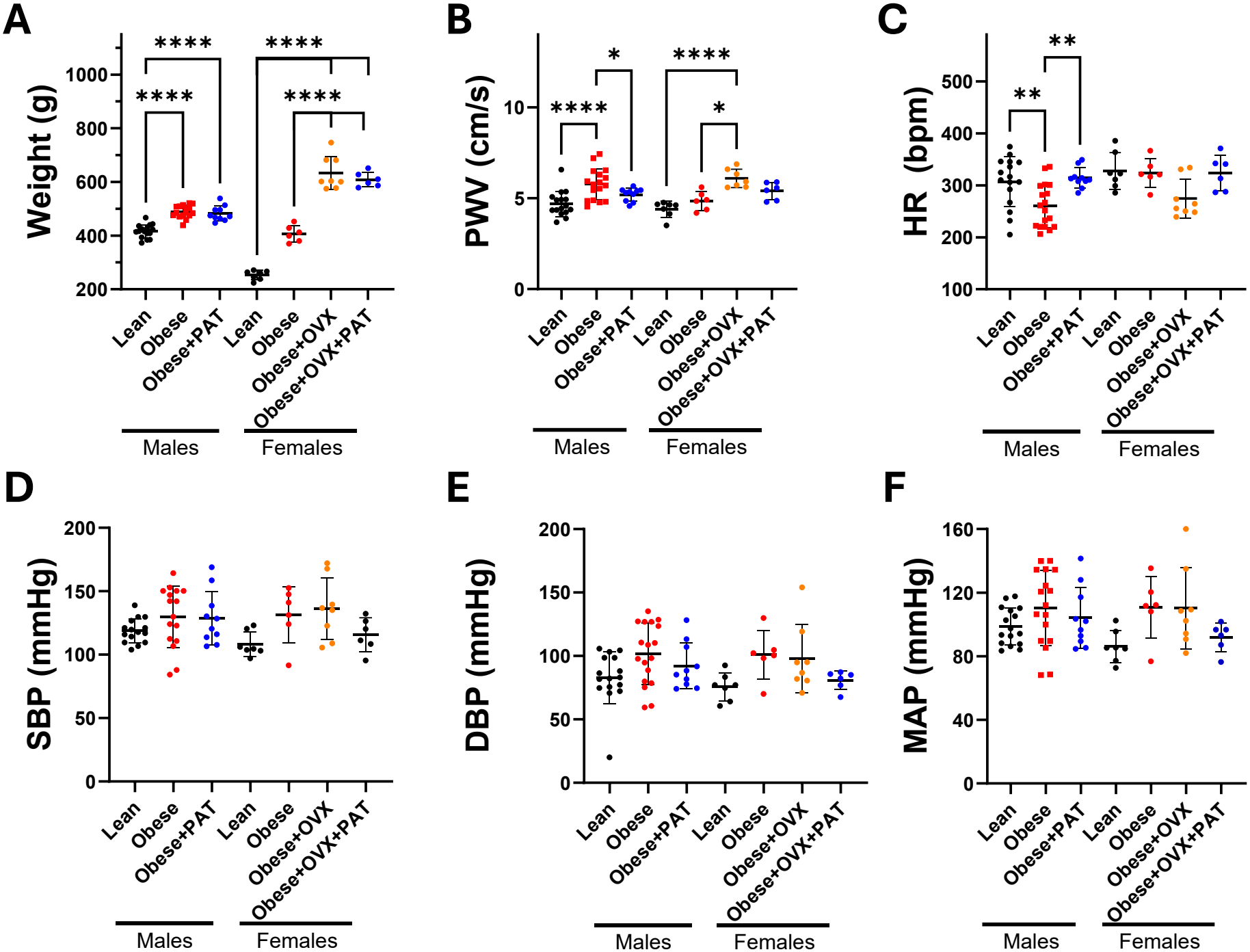
General physiological parameters. Physiological parameters of male (left) and female rats (right). **(A)** Weight is significantly higher in obese ZSF1 animals of either sex, with ovariectomy in females leading to a significant further increase, that is not changed by LOXL2 inhibition (lean males: 417±25g, n=16; obese males: 490±23g, n=16; p<0.0001; obese males + PAT: 483±28g, n=10; lean females: 253±17g, n=7; obese females 407±31g, n=6; p<0.0001; obese females OVX: 634±62g, n=8, p<0.0001); obese females OVX PAT: 609±27g, n=6). **(B)** Pulse wave is increased in both sexes with obesity (and ovariectomy in females) that is reversed / blunted by LOXL2 inhibition (lean males: 4.69±0.70cm/s, n=16; obese males: 5.77±0.85cm/s, n=17; p<0.0001; obese males PAT: 5.20±0.35cm/s, n=10; p0.02; lean females: 4.39±0.44cm/s, n=7; obese females 4.85±0.52cm/s, n=6; p=0.003; obese females + OVX: 5.40±0.48cm/s, n=6; p<000.1; obese females + OVX + PAT: 5.40±0.48cm/s, n=6; p=0.54). **(C)** Heart rate is lower in obese males and increases back to baseline in animals treated with PAT1251, while there is no change in females (heart rate: lean males: 307±48 beats per minute (bpm), n=16; obese males: 260±42bpm, n=18; obese males + PAT: 314±19bpm, n=10; lean females: 327±35bpm, n=7; obese females 323±28bpm, n=6; obese females + OVX: 275±37bpm, n=8; obese females + OVX + PAT: 324±34bpm, n=6). **(D)** Systolic blood pressure, **(D)** diastolic blood pressure, and **(E)** mean arterial blood pressure are unchanged throughout the groups (systolic blood pressure: lean males: 119±9.6 mmHg, n=15; obese males: 130±24mmHg, n=16; obese males + PAT: 129±21mmHg, n=10; lean females: 108±9.7mmHg, n=7; obese females 131±22mmHg, n=6; obese females + OVX: 136±24mmHg, n=8; obese females + OVX + PAT: 116±13mmHg, n=6). *p < 0.05; **p < 0.01; ***p < 0.001; ****p < 0.0001; DBP: diastolic blood pressure; HR: heart rate; MAP: mean arterial pressure; OVX: ovariectomy; PAT: PAT1251; PWV: pulse wave velocity; SBP: systolic blood pressure

### LOXL2 is transcriptionally regulated in males but not in females

We next assessed if the LOXL2 is activated via gene transcription in HFpEF. To this end, we examined LOXL2 mRNA expression by qPCR. We also examined the other family members (prototypic LOX and LOXL1, LOXL3, and LOXL4). *LOXL2* mRNA levels were significantly upregulated in hearts from male ZSF1 obese animals with HFpEF compared to lean ZSF1 controls (**Figure 6B**). *LOXL3,* and *LOXL4* mRNA levels were unchanged in obese males as compared to lean controls (**Figure 6 C, D)**. *LOX* and *LOXL1* mRNA levels exhibited a trend towards an increase, but this did not reach statistical significance (**Figure 6A, E**).

**Figure 6:**
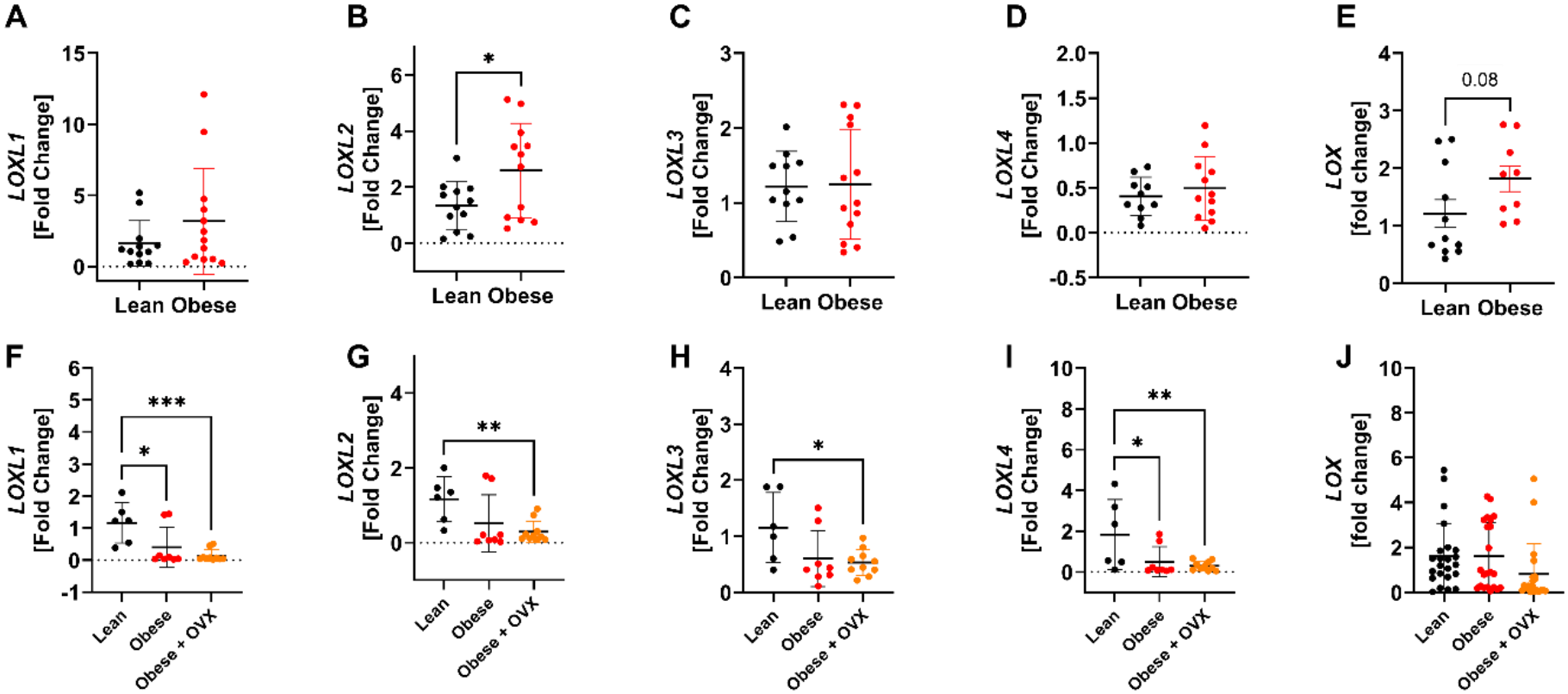
***LOXL2* and *LOX* gene expression in HFpEF (A)** *LOXL1* gene expression unchanged in left ventricles of male animals with HFpEF (obese cohort), though they are numerically higher (lean: n=12, 1.61±1.61, obese: n=13, 3.18±3.72, p=0.99). **(B)** *LOXL2* gene expression is elevated in left ventricles of obese male animals with HFpEF (lean: n=12, 1.34±0.85, obese: n=12, 2.56±1.68 p=0.03). There is no change in either *LOX3* **(C)** or *LOXL4* **(D)** gene expression in male rats with HFpEF (LOXL3: n=11, 1.22±0.47, obese: n=13, 1.25±0.74, p=0.99; LOXL4: lean: n=10, 0.40±0.21, obese: n=12, 0.49±0.35, p=0.73). **(E)** There is a trend towards increased *LOX* levels, though this does not reach statistical significance (lean: n=11, 1.21±0.80; obese: n=9, 1.82±0.67 p=0.08). **(F)** In females *LOXL1* gene expression is decreased in left ventricles of obese females with HFpEF, with and without ovariectomy (lean: n=6, 1.17±0.63; obese: n=8, 0.44±0.63, p=0.01; OVX: n=10, 0.14±0.18). The same pattern is also observed for *LOXL2* **(G)**, LOXL3 **(H)**, and *LOXL4 **(I)*** gene expression (LOXL2: lean: n=6, 1.17±0.60; obese: n=8, 0.52±0.77, p=0.09; OVX: n=10, 0.29±0.29; LOXL3: lean: n=6, 1.16±0.63; obese: n=8, 0.60±0.50, p=0.06; OVX: n=10, 0.53±0.23; LOXL4: lean: n=6, 1.84±1.71; obese: n=8, 0.50±0.74, p=0.03; OVX: n=10, 0.30±0.23). **(J)** *LOX* gene expression is comparable in left ventricles of lean females and obese females with HFpEF, with no significant decrease with ovariectomy (lean: n=23, 1.61±1.46; obese: n=22, 1.61±1.50, p=0.99; OVX: n=20, 0.81±1.36). * p <0.05; ** p < 0.01, *** p<0.001

In females, we compared *LOX and LOXL1 - 4* mRNA expression in the LVs from lean, obese, ovariectomized (OVX) obese groups (**Figure 6 F-J**). Unlike males, obesity alone did not lead to elevated *LOXL2* or *LOX* mRNA (**Figure 6 G, J**,). Similarly, there was no increase in any of the other LOXL isoforms, but also a decrease in some (**Figure 6F, H, I**). Contrary to our expectations, ovariectomy and the loss of the protective effects of estrogen did also not result in overexpression of either *LOX* or any of the *LOXL* isoform mRNA (**Figure 6F-J**).

Accordingly, we further assessed the cellular source of *LOXL2* mRNA using RNA Scope to identify LOXL2 mRNA expression in situ in the males only, given the lack of *LOXL1, 3,* and *4* changes in males and the absence of *LOXL1 - 4* changes in females. Both cardiac myocytes and cardiac fibroblasts robustly expressed LOXL2 mRNA. (**Figure 7**).

**Figure 7:**
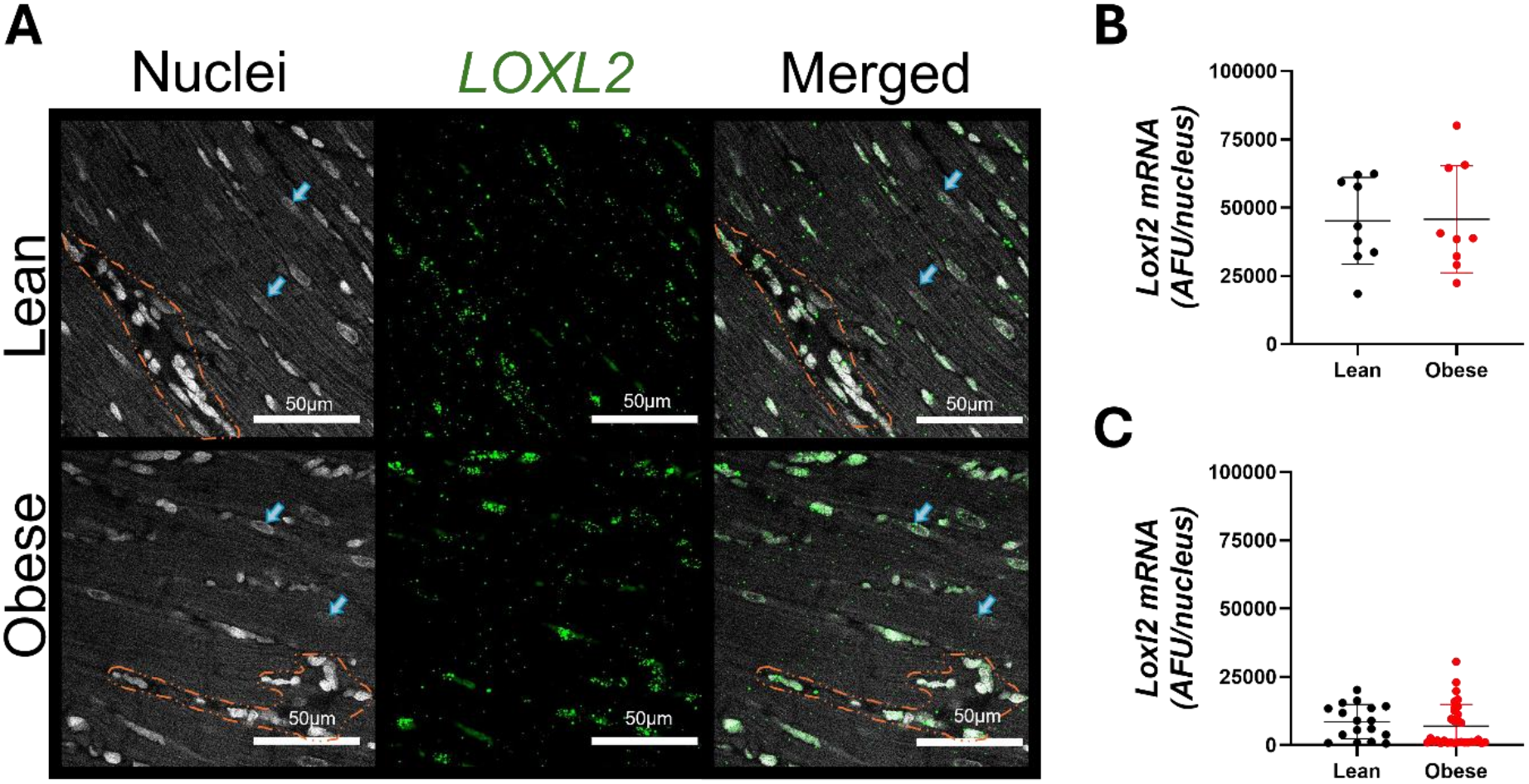
RNAscope of *LOXL2* in lean and obese male rats. **(A)** Representative images of RNAscope in left ventricular tissue of lean (top) and obese (bottom) males stained for nuclei (left), *LOXL2* (middle), and a merged image (right). Blue arrows point towards myocytes, with fibroblast being circled in orange. **(B)** There is no difference in *LOXL2* mRNA in myocytes (lean: n=9, 45,183±15,861 AFU/nucleus, obese: n=9, 45,741±19,576 AFU/nucleus) or **(C)** fibroblasts (lean: n=17, 8,556±6,284 AFU/nucleus, obese: n=31, 6,921±7,994 AFU/nucleus) between lean and obese males.

### LOXL2 inhibition fully reverses increased *LOXL2* mRNA but fails to reverse LOXL2 protein

In males with HFpEF LOXL2 inhibition with PAT1251 fully reversed elevated *LOXL2* mRNA **(Figure 8B**) and there was also a trend towards a decrease in *LOX* levels (**Figure 8E**). There was no change in *LOXL3* (**Figure 8C**) and *LOXL4* (**Figure 8D**) mRNA levels in the male obese PAT cohort though *LOXL1* decreased significantly below baseline (**Figure 8A**). The change in *LOXL2* with PAT1251 was absent in obese and ovariectomized females (**Figure 8G**), similar there was no change *LOX* mRNA after treatment with PAT1251 (**Figure 8J**). The levels of *LOXL1, 3,* and *4* mRNA were also unchanged compared to obese OVX after PAT1251 treatment (**Figure 8 F, H, I**). Furthermore, there was a substantial decrease in LOXL2 mRNA in the left ventricle of obese rats that were treated with PAT1251 (**Figure 9**).

**Figure 8:**
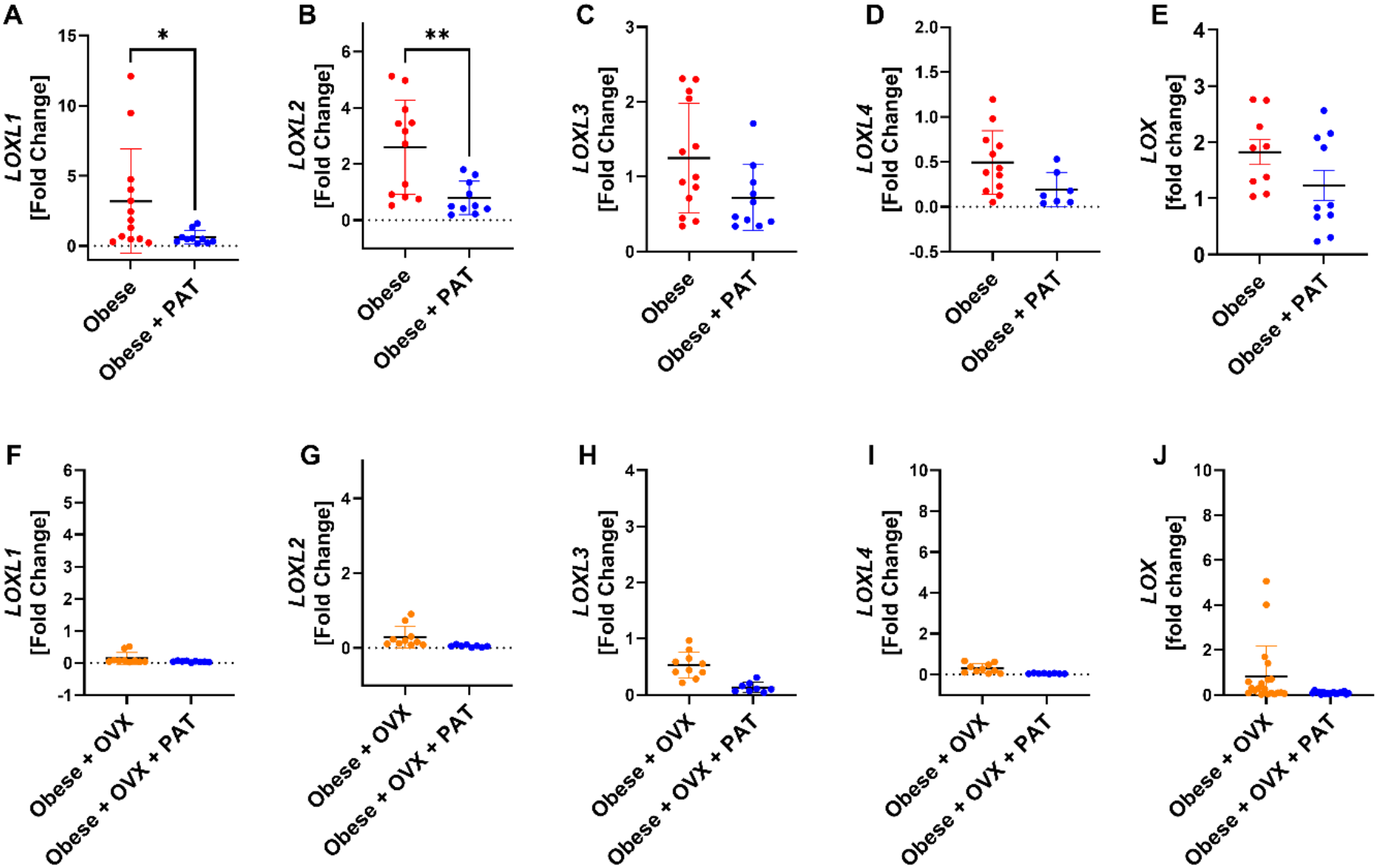
***LOXL2* and *LOX* gene expression after PAT1251 treatment (A)** *LOXL1* gene expression is lower in left ventricles of male animals with HFpEF (obese cohort), who were treated with the LOXL2 inhibitor PAT1251 (n=10, 0.61±0.48, p=0.04 vs. obese). **(B)** *LOXL2* gene expression is reversed in left ventricles of male animals with HFpEF (obese cohort), who were treated with the LOXL2 inhibitor PAT1251 (n=10, 0.80±0.59, p=0.003 vs. Obese). There is no significant change in *LOXL3* **(C)**, *LOXL4* **(D)**, or *LOX* **(E)** gene levels with PAT1251, though there is a trend towards lower levels in each (LOXL3: n=10, 0.72±0.44, p=0.93 vs. obese; LOXL4: n=10, 0.20±0.19, p=0.08 vs. obese; LOX: n=10, 1.23±0.85, p=0.11 vs. obese). In females there is no change of either *LOXL1* **(F)**, *LOXL2* **(G)**, *LOXL3* **(H)**, *LOXL4* **(I)**, or *LOX* **(J)** levels in obese females after ovariectomy that were treated with PAT1251 as compared to untreated obese females after ovariectomy (LOXL1: n=9, 0.04±0.02, p=0.95 vs obese + OVX + PAT; LOXL2: n=8, 0.05±0.03, p=0.73 vs. obese + OVX; LOXL3: n=8, 0.13±0.09, p=0.16 vs obese + OVX + PAT; LOXL4: n=8, 0.05±0.02, p=0.92 vs obese + OVX + PAT; LOX: n=18, 0.09±0.05, p=0.57 vs. obese). * p <0.05; ** p < 0.01, *** p<0.001

**Figure 9:**
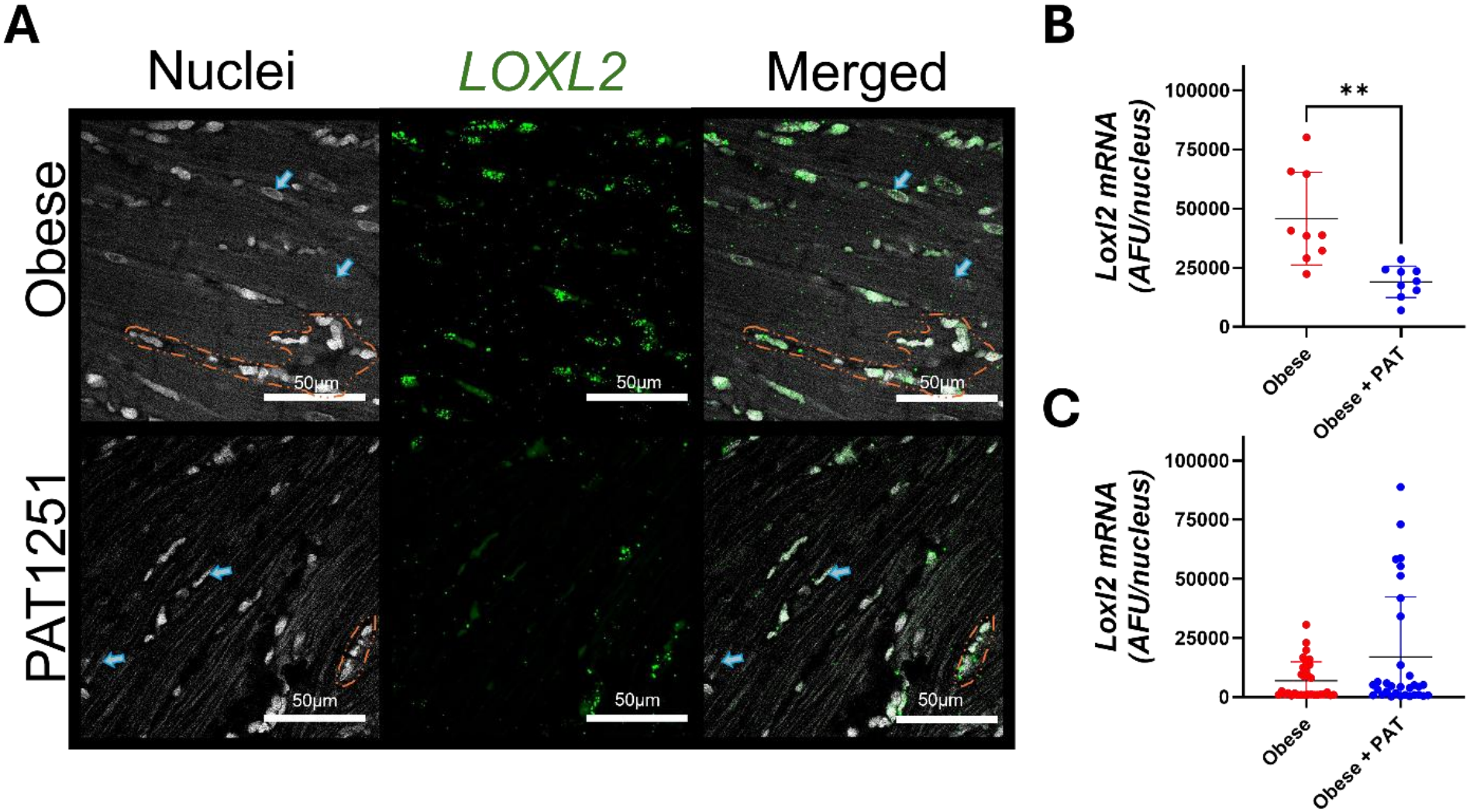
RNAscope of *LOXL2* in obese male rats with and without PAT1251. **(A)** Representative images of RNAscope in left ventricular tissue of obese (top) and PAT1251 trated (bottom) males stained for nuclei (left), *LOXL2* (middle), and a merged image (right). Blue arrows point towards myocytes, with fibroblast being circled in orange. **(B)** There is a significant decrease in *LOXL2* mRNA in myocytes (obese: n=9; 45,741±19,576 AFU/nucleus; obese + PAT: n=9, 19,046±6,645 AFU/nucleus, p=0.002) but not in **(C)** fibroblasts (obese: n=31; 6,621±7,994 AFU/nucleus; obese + PAT: n=32; 16,980±25,373 AFU/nucleus; p=0.06) between treated and untreated obese males.

Interestingly, while there was a similar trend of lower full length LOXL2 protein levels with PAT1251 in males (**Figure 10Bi**), this was not as pronounced as for *LOXL2* gene expression. However, processed LOXL2 was unchanged by PAT1251 treatment in animals with HFpEF (**Figure 10Bii**). Pro LOX was unchanged by PAT1251 in males (**Figure 10Ci**), but it significantly reduced active LOX protein levels (**Figure 10Cii**).

**Figure 10:**
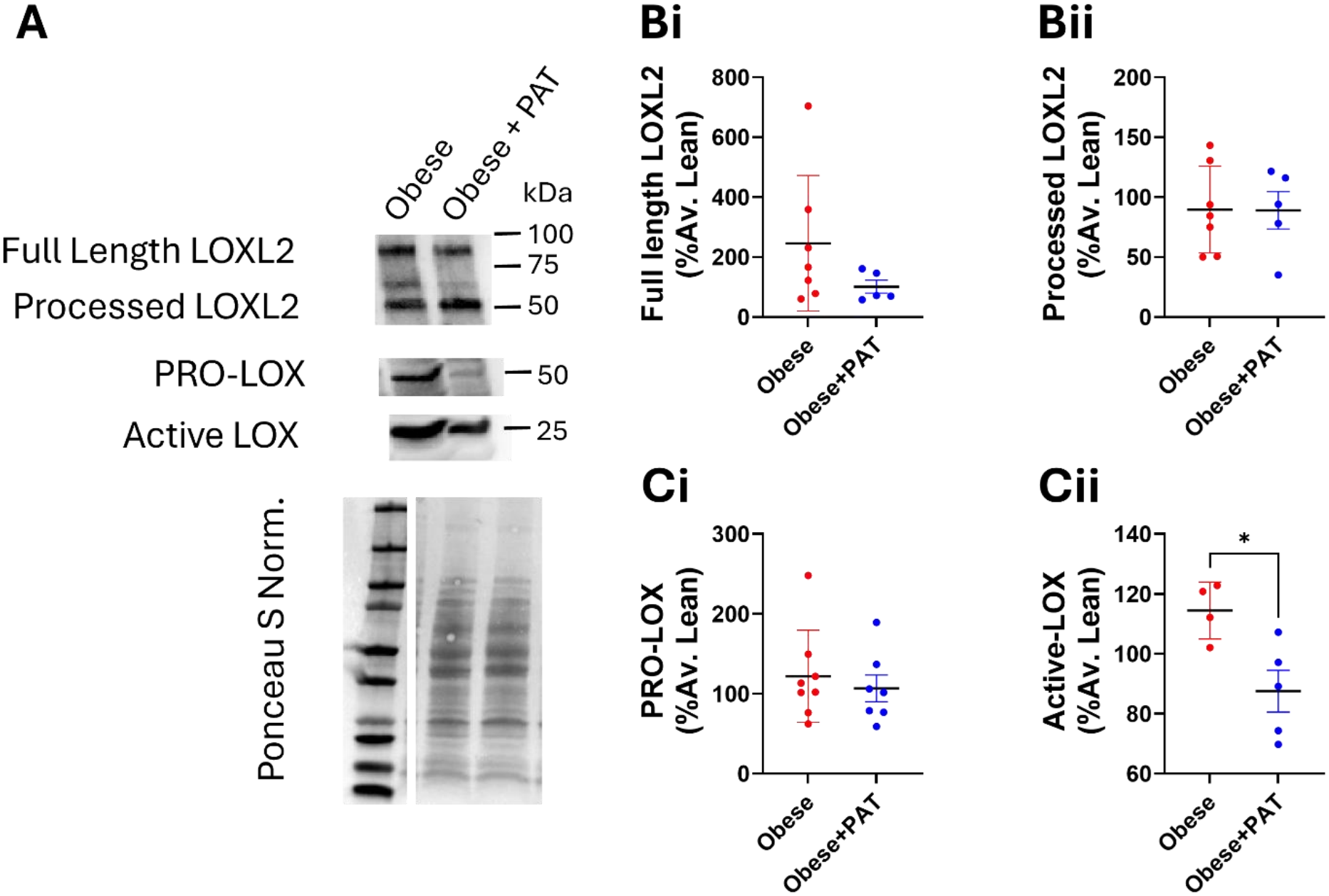
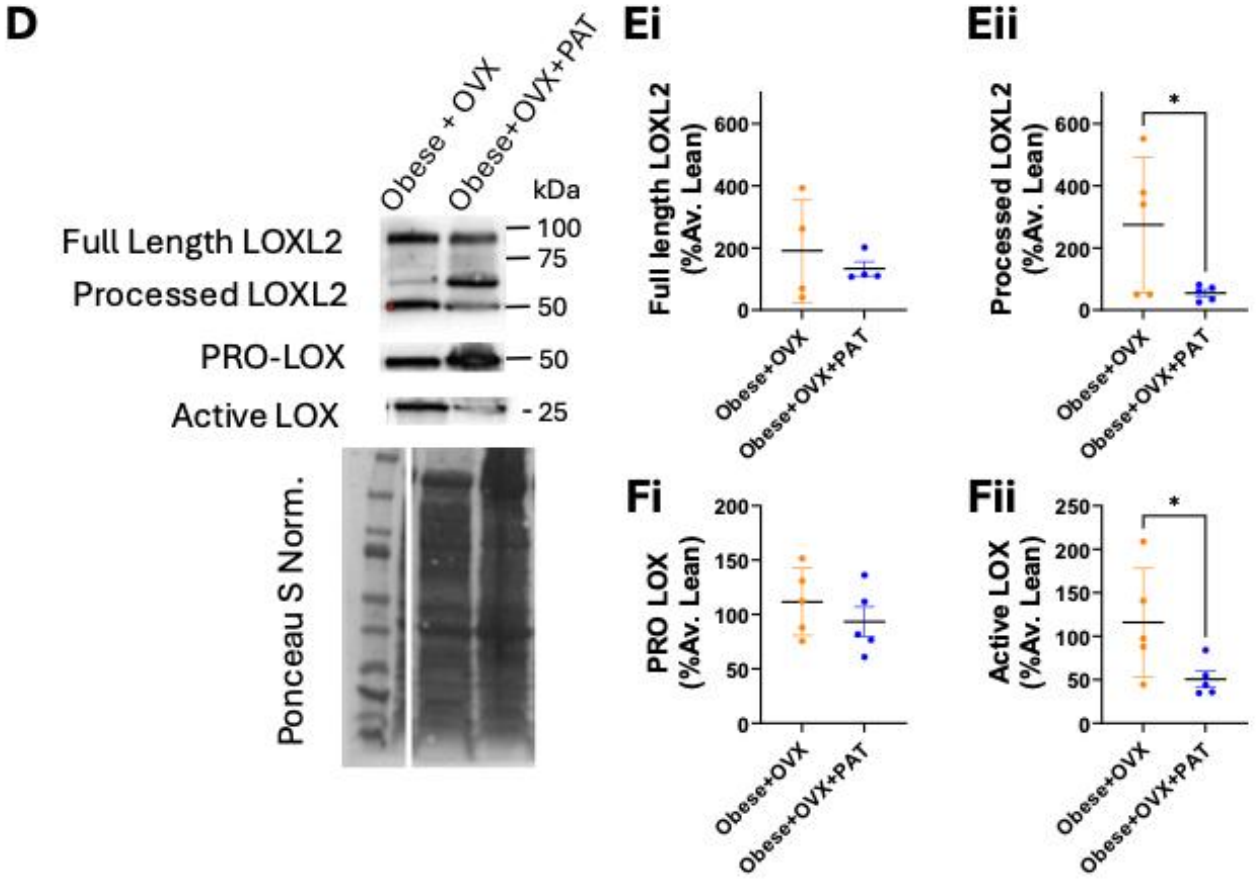
LOXL2 and LOX protein levels in extracellular matrix during HFpEF. **(A)** Representative Western Blots of LOXL2 and LOX in left ventricles from male rats. **(Bi)** Protein levels of full length LOXL2 are almost fully reversed in left ventricles of obese males with PAT1251 treatment - though this does not reach statistical significance (n=6, 149.8±126.6, p=0.15). **(Bii)** There is no change in processed LOXL2 protein levels (n=5, 89.0±34.9, p=0.97). **(Ci)** Protein levels of Pro-LOX do not change in PAT1251 treated animals (n=7, 106.±44.2, p=0. 85). **(Cii)** Active-LOX protein levels decrease significantly in obese animals treated with PAT1251 (n=5, 87.5±15.6, p=0.02). **(D)** Representative Western Blots of LOXL2 and LOX in left ventricles from female rats. **(Ei)** Protein levels of full length LOXL2 do not change significantly with PAT1251 treatment (n=4, 133.1±45.7, p=0.54). **(Eii)** There is a significant decreased in processed LOXL2 protein levels in obese females treated with PAT1251 (n=5, 54.8±23.9, p=0.04). **(Fi)** Protein levels of Pro-LOX do not change significantly with PAT1251 treatment (n=5, 93.5±30.2, p=0.37). **(Fii)** However, active-LOX protein levels do decrease in PAT1251 treated animals (n=5, 50.6±20.4, p=0.04). * p <0.05; ** p < 0.01, *** p<0.001

In females, LOXL2 inhibition with PAT1251 resulted in no change of full length LOXL2 protein levels (**Figure 10Ei**), but a significant decrease of processed LOXL2 (**Figure 10Eii**). Pro LOX was unchanged by PAT1251 in obese females with ovariectomy (**Figure 10Fi**), but significantly reduced active LOX protein levels (**Figure 10Fii**), mimicking the results seen in males.

## Discussion

In this study, we compared the sex-specific involvement of matrix remodeling enzymes in HFpEF. Given the complexity of HFpEF, establishing an ideal model has been a challenge for the field. Of the multiple models tested, many simply focus on increased afterload, which do not recapitulate the key findings of metabolic derangements seen in HFpEF.^34^ We used a 2-hit model in obese ZSF1 rats that reportedly replicates several major facets of human HFpEF and which is regarded to be one of the most complete HFpEF models currently available.^6,21–23^ This model elicits concomitant metabolic derangements due to double leptin receptor defect and pulmonary hypertensive stress (using the VEGFR2 inhibitor SU5416; 100 mg/kg subcutaneous); **Figure 1**.^22^ Importantly, and unique to this model, female ZSF1 rats are reported to also develop HFpEF, with exaggerated cardiac stiffness with aging.^35^

Our studies showed the development of appreciable cardiovascular changes and HFpEF in male ZSF1 rats. Specifically, IVRT was significantly prolonged, MV E/e’ significantly increased, and GLS was significantly impaired in the obese male cohort, indicating robust manifestation of diastolic dysfunction. However, ejection fraction was preserved throughout the experimental period across all cohorts, supporting the development of HFpEF. Consistent with prior studies, we confirmed that E/A ratio remained non-characteristic.^6^ Of note, we observed modest LV dilation, suggesting that the model may be prone to developing HFrEF.

Prior studies have shown that the ZSF1 rat model suitably recapitulates the major features of human HFpEF in males and females alike.^35^ In contrast with these reports, we found an incomplete penetrance of the HFpEF phenotype in young females in this model, even with bilateral ovariectomy. These findings question the conventional paradigm of the protective effect of estrogen against heart disease in females. Further, these findings suggest that chronologic aging itself likely plays an important role in the development of HFpEF in females.^36^ Thus additional studies in which the effect of chronologic aging, with or without ovariectomy, are warranted to deconvolve the effects of menopause from those of chronologic aging. Furthermore, we observed that, much like in males, the model is prone to developing HFrEF.

Growing evidence implies that the collagen crosslinking amine oxidase LOXL2 is a key mediator of fibrosis in general, and of cardiac and vascular remodeling in particular, with substantially elevated LOXL2 expression as a hallmark of fibrotic pathology in various organs.^20,37–39^ As an extracellular enzyme, LOXL2 catalyzes lysine residue oxidation in collagen and elastin and creates covalent crosslinks that increase ECM (extracellular matrix) stiffness. LOXL2 overexpression enhances matrix deposition and structural ECM remodeling, thereby modifying cellular behavior, promoting myofibroblast activation and sustaining chronic tissue injury responses.^38^ Although its role in cardiovascular diseases with fibroproliferative features has been investigated, the underlying mechanisms remain only partially defined. Importantly, while LOXL2 influences the same major organ systems and functions in both sexes, our studies reveal sex-dependent differences in the context of HFpEF. Our study shows that LOXL2 is activated via transcriptional mechanisms in males only. We have shown that full length LOXL2 expression is higher in males in response to hemodynamic and metabolic insults, while processed LOXL2 is higher in females. This presents an intriguing sex-difference, as full length LOXL2 is shown to exhibit a substrate preference for Collagen IV and processed LOXL2 preferentially uses Collagen I as a substrate.^40^ These differences in LOXL2 processing suggest that males would accumulate sheet-like collagen IV while females would accumulate fibrillar collagen I in the left ventricle in this model. These findings also suggest a potentially unique difference in matrix composition in male vs. female LV in response to hemodynamic and metabolic stress. As collagen I deposition causes a more aggressive ventricular stiffening, this may explain why the female obese rats did not exhibit a strong HFpEF phenotype but rather exhibit more pronounced features of HFrEF than males. However, whether this sex-effect is a feature of the model of choice or broadly applicable to other models of HFpEF remains to be further examined.

In males, indices of HFpEF returned to normal after treatment with PAT-1251, suggesting that LOXL2 mediated remodeling plays a notable role in the development of male HFpEF in this model. These findings align with published literature that positions LOXL2 as a mechanistic contributor to maladaptive fibrosis and adverse remodeling.^20^ Finally, the marked benefit noted using PAT-1251 despite a modest magnitude change in LOXL2 protein abundance suggests that LOXL2 activity is elevated in spite of stable protein levels. This points to elevated substrate availability, as would arise from rapid synthesis of matrix proteins, which is shown to arise in the HFpEF heart through a marked elevation in TGF-β1 signaling.^41,42^Interestingly, PWV was significantly elevated in the obese male cohort, suggesting increased arterial stiffness, which was reversed by LOXL2 inhibition using PAT-1251. However, blood pressure, vascular reactivity, and mechanical properties were similar in the PAT-1251 treated and untreated groups. These findings rule out the involvement of passive stiffening or cell function as key drivers of in vivo arterial stiffening, and point to alternative mechanisms such as cell stiffness or secondary effects of metabolic derangements which remain to be further examined.

Our study has several limitations. First and foremost, animal models of HFpEF do not fully resemble human disease.^6^ Existing models do not advance to end-stage heart failure or exhibit premature mortality, and most capture only selected risk-factor driven aspects of HFpEF rather than the full complexity of the syndrome.^6^ We chose the ZSF1 rat, which remains one of the most widely used preclinical model for investigating metabolic syndrome-driven HFpEF and its progression to pulmonary hypertension. However, female animals were protected from HFpEF, and ovariectomy was not sufficient to remove this protection. Further chronologic aging might be required to strongly develop HFpEF in obese ZSF1 females. Additionally, while the animals did preserve systolic function, there was a distinct lack of severe cardiac remodeling and a trend towards ventricular dilation, which is in contrast to some of the prior publications on the ZSF1 model.^6^ Lastly, the relationship between elevated LOXL2 protein levels and the reversal thereof was not as pronounced in males (and absent in females), as would have been expected given the physiological results of LOXL2 inhibition in vivo – which might hint at off targets effects of PAT1251 (e.g., LOX or other LOXL isoforms).

In conclusion, this study demonstrates that the male HFpEF can be driven by metabolic syndrome at relatively young age and involves matrix remodeling through the LOX family. In contrast, females are refractory to HFpEF development in young age despite obesity, metabolic derangements, or estrogen status, and likely require chronologic aging as an additional factor. Our study also illustrates the benefit of selectively targeting LOXL2 or LOXL1 in male HFpEF. These results provide initial evidence that male and female HFpEF progress have a distinct etiology and require further sex-specific investigations to fully uncover the underlying differences.

## Acknowledgments

None

---

**Supplemental Figure 1:**
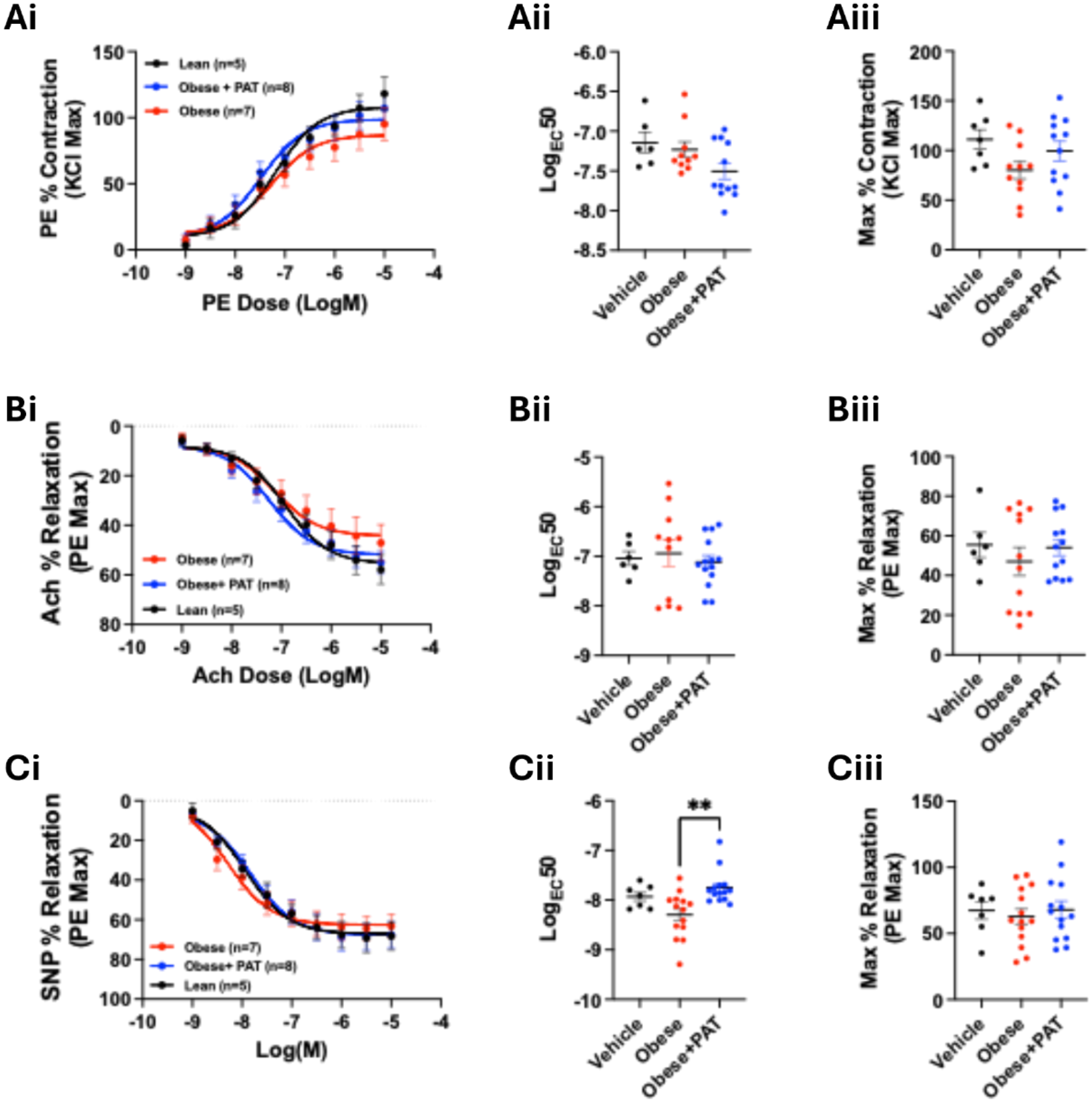
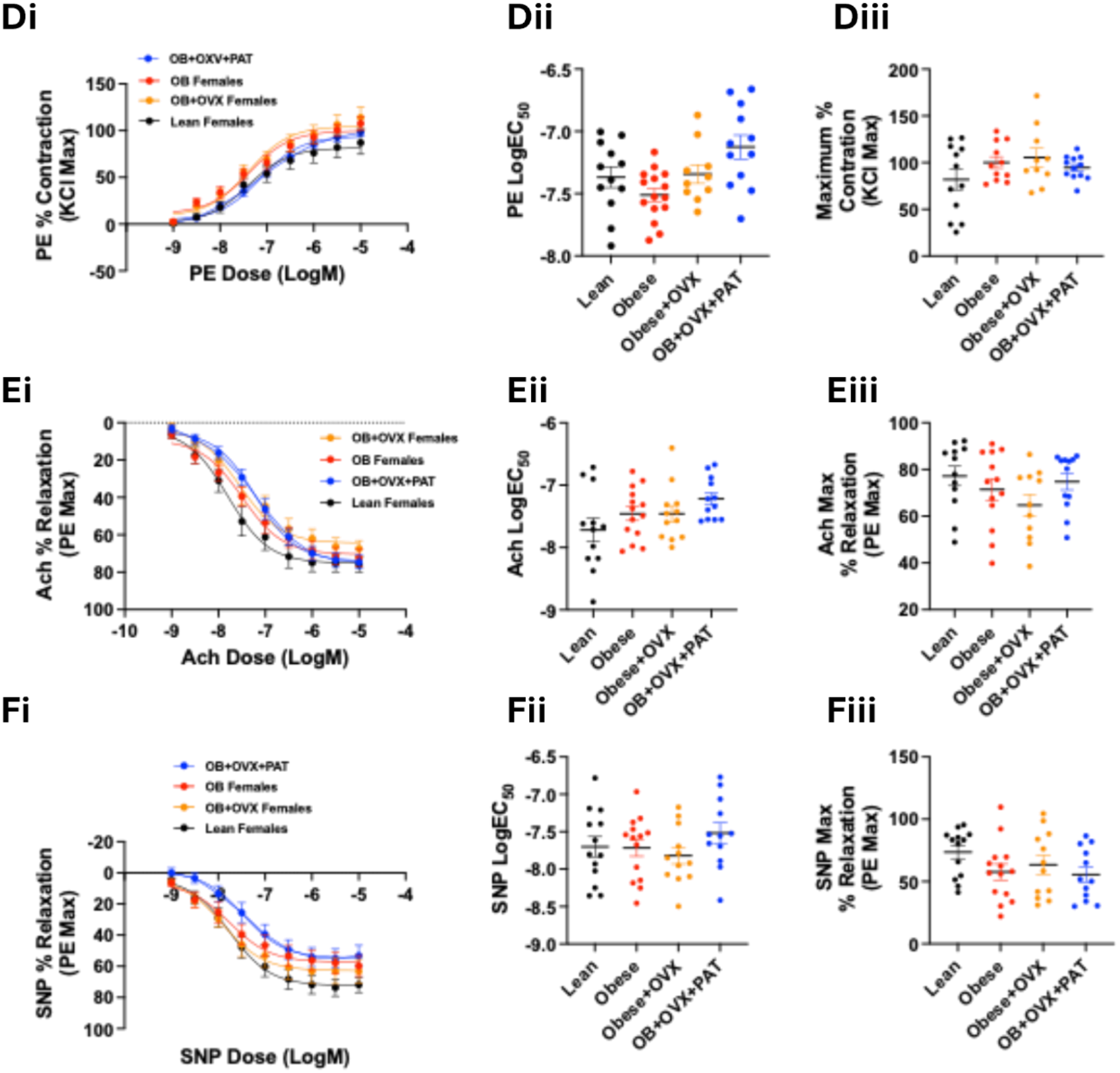
Aortic vasoreactivity. **(A)** Panel Ai depicts the vasoconstrictive response of aortic rings to increasing doses of phenylephrine (PE) in males. Panels Aii depicts the Log_EC_50 and Aiii the maximum contraction, neither of which are significantly different from lean controls. **(B)** Panel Bi depicts the vasodilatory response of aortic rings to increasing doses of acetylcholine (Ach, endothelium dependent response) in males. Panels Bii depicts the Log_EC_50 and Biii the maximum relaxation, neither of which are different from lean rats. **(C)** Panel Ci depicts the vasodilatory response of aortic rings to increasing doses of sodium nitroprusside (SNP, endothelium independent response) in females. Panels Cii depicts the Log_EC_50 and Ciii the maximum relaxation, neither of which are significantly different compared to lean controls, though there is significant increase in the Log_EC_50 in obese males that are treated with PAT1251 compared to the untreated obese animals. **(D)** Panel Di depicts the vasoconstrictive response of aortic rings to increasing doses of phenylephrine (PE) in females. Panels Dii depicts the Log_EC_50 and Diii the maximum contraction, neither of which are significantly different in either group **(E)** Panel Ei depicts the vasodilatory response of aortic rings to increasing doses of acetylcholine (Ach, endothelium dependent response) in females. Panels Eii depicts the Log_EC_50 and Eiii the maximum relaxation, neither of which are significantly different in either group. **(F)** Panel Fi depicts the vasodilatory response of aortic rings to increasing doses of sodium nitroprusside (SNP, endothelium independent response) in females. Panels Fii depicts the Log_EC_50 and Fiii the maximum relaxation, neither of which are significantly different compared to lean controls.

**Supplemental Figure 2:**
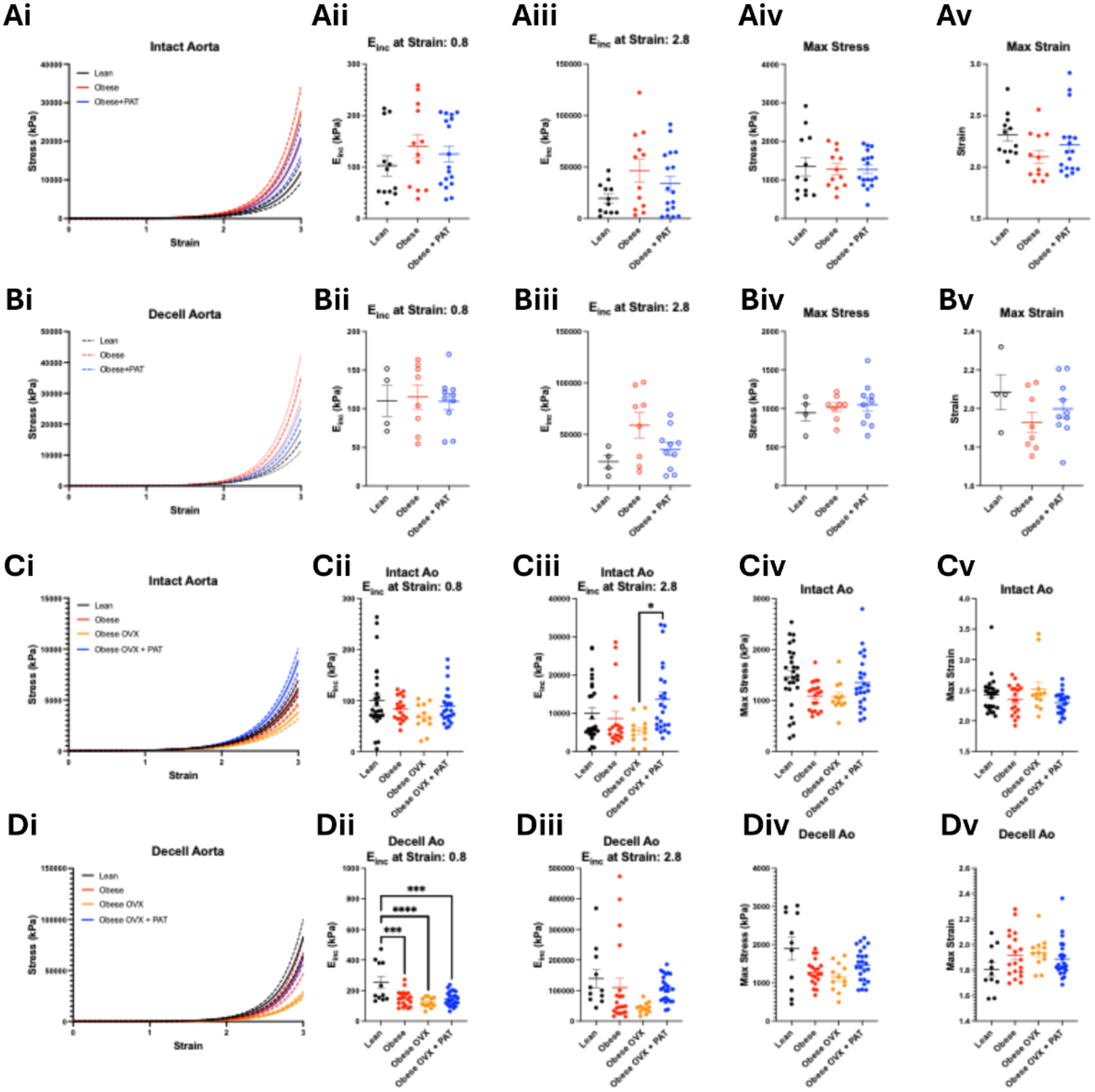
Aortic tensile properties. **(A)** Figure Ai depicts the stress strain relationship in intact aortas from male animals. Aii shows the incremental stress at a strain of 0.8. Aiii shows the incremental stress at a strain of 2.8. Aiv shows the maximal stress in all groups. Av shows the maximal strain in all groups. There is no significant difference in any of the groups. **(B)** Figure Bi depicts the stress strain relationship in decellularized aortas from male animals. Bii shows the incremental stress at a strain of 0.8. Biii shows the incremental stress at a strain of 2.8. Biv shows the maximal stress in all groups. Bv shows the maximal strain in all groups. There is no significant difference in any of the groups. **(C)** Figure Ci depicts the stress strain relationship in intact aortas from female animals. Cii shows the incremental stress at a strain of 0.8. Ciii shows the incremental stress at a strain of 2.8. Civ shows the maximal stress in all groups. Cv shows the maximal strain in all groups. **(D)** Figure Di depicts the stress strain relationship in decellularized aortas from female animals. Dii shows the incremental stress at a strain of 0.8. Diii shows the incremental stress at a strain of 2.8. Div shows the maximal stress in all groups. Dv shows the maximal strain in all groups.

